# Cortical functional hierarchy constrains developmental outcome after sensory restoration

**DOI:** 10.64898/2026.12.08.772192

**Authors:** Nabin Koirala, Karl-Heinz Nenning, Aahana Bajracharya, Mickael L.D. Deroche, Sara Neumann, Jace Wolfe, Vincent L. Gracco

## Abstract

Early sensory experience shapes the emergence of large-scale cortical organization during childhood, yet how the subsequent restoration of these sensory losses alters this organization, and whether such alterations carry functional significance, remains unclear. We studied children with congenital severe-to-profound hearing loss whose hearing was restored with cochlear implants as a model of sensory restoration. Cortical gradients were derived from fNIRS-based functional connectivity during naturalistic movie viewing in 74 children: 49 with cochlear implants (CI) and 25 typically hearing (TH) peers. To test whether organizational differences relate to developmental outcome, the CI cohort was stratified by language competence into high-language (CI-H) and low-language (CI-L) groups. In TH children, the principal gradient ran from dorsal attention at one end to visual and language systems at the other whereas in both CI groups, the same end was occupied by ventral attention and language. Network dispersion, a measure of internal functional differentiation, was reduced in CI children within the transmodal (default mode) and visual system, whereas dispersion within the language network did not differ significantly from typically hearing peers. Despite similar reorganization of the principal gradient, CI-H and CI-L children differed in frontoparietal control network dispersion along the third gradient, with CI-H resembling TH children. These findings suggest that restored hearing is accommodated by a reorganized cortical hierarchy rather than a return to typical organization, and that developmental outcomes after sensory restoration are constrained by the degree of functional differentiation maintained within this hierarchy.

**Significance Statement:** Early hearing experience helps shape how the brain develops, but it remains unclear how the brain adapts when hearing is restored after years of deprivation. We found that children who received cochlear implants developed patterns of brain organization that differed from those of children with typical hearing. Among children with cochlear implants, better language outcomes were associated with greater differentiation in brain systems involved in planning and control, rather than with the overall pattern of brain reorganization. These findings suggest that restoring sensory input alone may not be sufficient to support typical development, as the way the developing brain organizes itself may help explain differences in language development.

## Introduction

Early sensory experience plays a fundamental role in shaping the organization of cortical circuits, and disruptions to sensory input during sensitive developmental periods can lead to large-scale reorganization of brain networks. Congenital deafness represents a well-characterized example of this process, as the absence of auditory input during early life alters the maturation of neural systems supporting speech, language, and higher-order cognition^1–3^. These network-level alterations have cascading consequences for language acquisition, executive functioning, and academic achievement, even in children who receive early intervention^4^. Cochlear implantation (CI) during early development partially restores auditory-driven activity and initiates plastic reorganization across auditory and multisensory networks that extend over years and varies considerably across individuals. In this context, cochlear implantation provides a natural model for examining how cortical systems reorganize after early sensory deprivation and restoration and understanding experience-dependent plasticity following early connectome disruption.

Recent models based on manifold learning characterize the organization of the human brain along large-scale functional axes, with the most prominent extending from unimodal sensory regions to transmodal integrative systems^5,6^. This gradient-based approach identifies low-dimensional axes of functional connectivity variation, providing a framework for mapping macroscale cortical organization. Importantly, this organization is not fully established at birth^7^ but emerges and is refined across childhood and adolescence, with developmental changes in the balance between unimodal sensorimotor and higher-order association systems^8^. Sensory experience is therefore likely to play an important role in shaping the trajectory of maturation and refinement of large-scale cortical architecture. Evidence from cross-modal plasticity further suggests that sensory deprivation does not result in indiscriminate functional reassignment of deprived cortical regions. Rather, when deprived cortex is recruited by the remaining senses, its functional responses often remain constrained by pre-existing functional specialization^9–12^. These findings have shifted the conceptual framework from simple sensory substitution toward supramodal and task-based accounts, in which cortical regions retain aspects of their intrinsic functional organization while adapting to changes in their dominant input channel^13^. More recent work examining macroscale cortical organization has extended this principle, suggesting that despite substantial reorganization near deprived sensory systems, higher order aspects of cortical organization may remain relatively preserved in congenital sensory deprivation^14,15^. Together, these findings suggest that developmental plasticity operates within constraints imposed by an underlying large-scale cortical architecture.

However, a critical question remains: can a cortical architecture that accommodates the developmental loss of a sensory modality accommodate its subsequent restoration? More specifically, does neural reorganization that emerges in the absence of sensory input remain beneficial once that input is restored, or might it contribute to variability in subsequent developmental outcomes? In children with congenital deafness, auditory input is absent during an early period of cortical development and subsequently restored through electrical stimulation of the auditory system. Despite increasingly early implantation and substantial advances in clinical management, developmental outcomes remain remarkably heterogeneous. Among children who receive cochlear implants early in life, spoken language abilities at school age range from age-appropriate performance to severe delays, and established clinical and demographic factors, including age at implantation, duration of auditory deprivation, residual hearing, device use, and communication mode, account for only a modest proportion of this variability^16–18^. A dominant explanation for this unexplained variability has focused on cross-modal reorganization of auditory cortex. However, the functional significance of such reorganization remains unresolved, with evidence supporting both maladaptive consequences and potentially adaptive scaffolding for subsequent development^19–22^. Focusing exclusively on local reorganization of auditory cortex may therefore provide an incomplete account of the neural consequences of early auditory deprivation and restoration. Examining neural organization at the level of large-scale cortical architecture provides an opportunity to characterize how deprivation and restoration reshape the organization of the developing connectome, and, importantly, whether variability in developmental outcomes is associated with reorganization of deprived sensory cortex or with individual differences in the broader cortical systems that integrate and interpret restored auditory input.

Here, we used whole-head functional near-infrared spectroscopy (fNIRS) during naturalistic movie viewing to characterize large-scale cortical organization in children with CI. Naturalistic stimulation provides an ecologically valid framework for probing cortical hierarchy by eliciting rich, multimodal, and temporally structured patterns of neural activity, while fNIRS enables the investigation of functional brain organization in children for whom MRI is challenging. We addressed two primary questions. First, how does restoration of auditory input following early deprivation reshape macroscale cortical organization, and which aspects of hierarchical organization remain preserved? Second, what features of this organization are associated with variability in developmental outcomes? Specifically, is variability associated with reorganization of deprived sensory cortex, or with individual differences in the differentiation of higher-order cortical systems? We hypothesized that auditory restoration would be associated with reorganization of macroscale cortical hierarchy while preserving aspects of its broader functional organization, and that variability in language outcome would be more strongly related to higher-order network differentiation than to reorganization of auditory cortex itself.

## Methods

### Participants

A total of 74 children (ages 7-17 years) participated in the study, of which 49 children had congenital bilateral severe-to-profound hearing loss and wore cochlear implants (CI) and 25 were typically hearing (TH) children. Inclusion criteria were: At least one CI by 4 years of age; primary communication via listening and spoken language in American English (i.e., limited use of sign language in most daily listening settings); minimum of 6 hours of CI use per day as indicated by data logging or parent report. Exclusion criteria: additional disabilities that could induce delays in language development; anatomical abnormalities that could cause delays in language development such as ossification after bacterial meningitis, cochlear nerve deficiency, or significant cochlear deformities (additional details on demographics, therapy attendance and speech recognition performance are reported in our previous studies^23^. All implanted children had similar aided thresholds, around 20-30 dB at frequencies between 250 and 6000 Hz, implying that they were all properly fitted. 44 children were bilaterally implanted with the second implantation occurring about 16-17 months after the first implant. The children with CIs were further divided into two groups with significantly different language abilities based on their standard scores on the Clinical Evaluation of Language Fundamentals - Fifth Edition (CELF-5)^24^. The CELF-5 is one of the most common tests to determine language aptitude in children with hearing loss^25,26^. The children with good language outcome, hereafter High Language group (CI-H; N = 25) had a composite score of 100 or more on the CELF-5, whereas those with the poor language outcome post-implantation, hereafter Low Language group (CI-L; N = 24) had a composite score of 85 or less on the CELF-5. Please refer to our previous publication^27^ for details on demographics and distribution of scores (note: one participant did not complete the movie watching paradigm, hence the number of CI children in this study is 49 instead of 50 in the previous publication).

### Experiment Setup and Data Acquisition

Brain activity was collected using fNIRS from 122 channels and was recorded using 39 LED sources and 31 detectors from the NIRScout system developed by *NIRx Medical Technologies LLC* (https://nirx.net/), (see methodological pipeline in **Figure 1**). Each source emitted near-infrared light at two wavelengths: 760 and 850 nm. An EasyCap (EASYCAP GmbH, Germany) was used to secure the sources and detectors, and their positions were registered using the Structure Sensor Pro application by Occipital Inc. (https://structure.io/structure-sensor-pro) with three fiducials (nasion and left/right pre-auricular point) and later digitized using the FieldTrip Matlab toolbox^28^. The experiment was conducted in a dimly lit and quiet (e.g., background noise measured at 35 dBA or less) room with participants seated comfortably upright in an adjustable chair. Participants were instructed to remain relaxed and to refrain from excessive movement. After positioning fNIRS probes over the head, fNIRS data recording was initiated, with a ten-minute recording while the subjects were watching a continuous movie clip from *Despicable Me*^29^.

**Figure 1:**
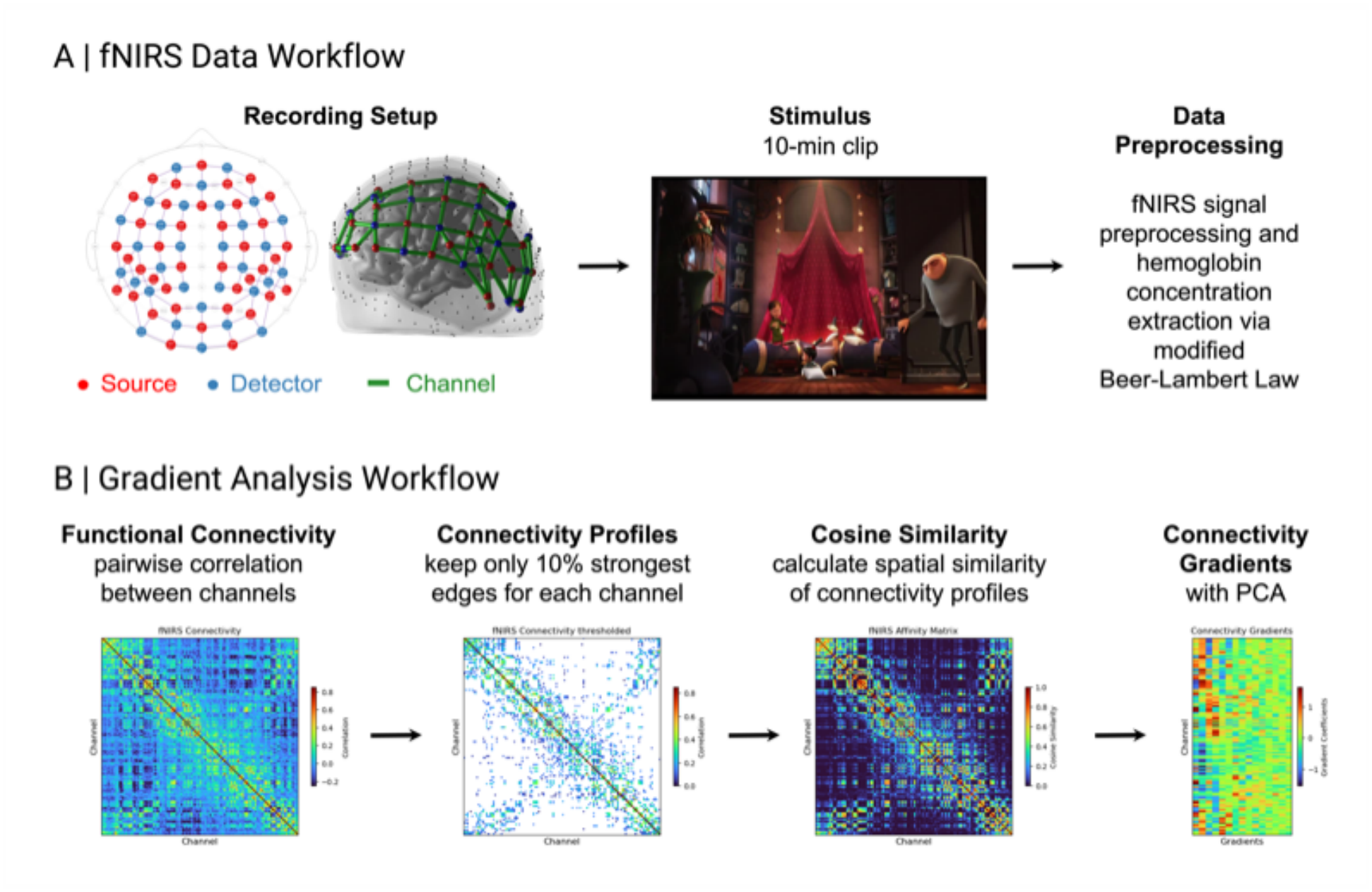
Methodological workflow of the data analysis.

#### Clinical Measures

We acquired several clinically relevant measures from the participants to assess the impact of intervention timing and overall development. The following variables were obtained for each child with a CI: age of first hearing aid fitting, age of first CI, duration of deafness prior to first (and/or second) CI, side of implantation, time between bilateral implantation, age of testing and head size.

#### Behavioral measures

All participants completed a battery of audio and speech tests using the Pediatric Minimum Speech Test Battery (PMSTB) protocol^30^ and consonant– nucleus–consonant (CNC) test^31^ along with standardized assessments of language and reading skills. Speech recognition scores for the CI group were recently reported and differed substantially from those of typical hearing children^23^. Each child’s reading ability was assessed using the third edition of the Reading Inventory and Scholastic Evaluation (RISE), a 45- to 60-minute computer-administered reading components assessment comprising six subtests specifically designed for grades 3-12. The six subtests include: Word Recognition and Decoding (WRDC); Vocabulary (VOC); Morphology (MORPH); Sentence Processing (SEN); Efficiency of Basic Reading Comprehension (EFFIC); and Reading Comprehension (RCOMP), each of which targets a specific or foundational subskill related to reading comprehension performance. The subtests are modeled on the kinds of academic materials (words, sentences, and passages) that are encountered in school curricula and designed to target a wider range of below-grade-level at-risk readers^32^. The subtests are moderately to strongly correlated with each other indicating that they are measuring distinct yet overlapping aspects of reading ability^32^. The RISE implements an item response theory (IRT) framework to facilitate result comparison across different test forms. In this approach, each of the six subtests is scaled to have a mean of 250 and standard deviation of 15, while adhering to a scale constraint with a minimum value of 190 and maximum value of 310 for each grade level ranging from 3^rd^ to 12^th^ grade^32^.

All experimental procedures were approved by the Institutional Review Board (IRB) of the data collection site (Hearts for Hearing) and subjects’ written informed consent was obtained from their legal guardian. Each participant was compensated financially for their participation and the experiment was conducted with the ethical guidelines as outlined in the declaration of Helsinki and was approved by the Western Institutional Review Board (reference #20190882).

### Data Processing

#### Preprocessing

All data were processed offline. Raw light intensity measurements were obtained from the *Aurora fNIRS* acquisition software and converted to .nirs format using an in-house MATLAB (MathWorks INC., USA) script based on HomER^33^. Preprocessing was then performed using the NeuroDOT toolbox^34^. Specifically, the log-mean of the raw signals was subjected to a series of steps including detrending, high-pass filtering at 0.009 Hz, low-pass filtering at 1 Hz, global signal regression, subsequent low-pass filtering at 0.5 Hz, resampling to 1 Hz, and a final low-pass filter at 0.08 Hz. This was followed by converting the processed data into optical density (OD)^35^, where the change in light observation referred to as delta optical density (ΔOD) was calculated from the normalized changes in light incident on a detector from a source position.^36–38^. To assess functionally evoked changes in cortical oxyhemoglobin (HbO) and deoxyhemoglobin (HbR) relative concentrations (expressed in µM), the modified Beer-Lambert Law^39^ was applied to the optical density data that includes an age-dependent constant differential path length factor (4.99 + 0.067*Age^0.814^)^40,41^. NFRI function^42^ was used to extract the Montreal Neurological Institute coordinates (MNI) to map into Brodmann atlas (see network allocation in **Supplementary Figure 1**). Functional connectivity matrices were computed for HbO, HbR, and total hemoglobin (HbT) by calculating pairwise Pearson correlation coefficients across the entire time series (600 s) from each of the 122 channels. The resulting 122 × 122 channel-space connectivity matrices were then subjected to gradient analysis. Only the results from HbT are considered in the main manuscript, and the results from HbO and HbR are provided in the **Supplementary Materials**.

#### Connectivity Gradients

Connectivity gradients were established based on a functional connectivity matrix that is thresholded channel-wise (i.e., row-wise), retaining only the strongest positive connectivity structure. For each channel, the 10% strongest positive connections were preserved^6,43^. Subsequently, cosine similarity was used to construct an affinity matrix representing the spatial similarity of functional connectivity patterns between all channels, with weights ranging from 0 (no similarity) to 1 (high similarity). To derive low-dimensional representations of functional connectivity, referred to as connectivity gradients, we applied Principal Component Analysis (PCA) to the affinity matrix. PCA was selected based on evidence of superior reliability and predictive validity^44^. For more details, please refer to our previous publications^6,43^ and the workflow is illustrated in **Figure 1**.

Group-level connectivity gradients were established based on the average connectivity matrix in each group, i.e. typically hearing, CI low language, and CI high language. Individual-level connectivity gradients were derived from subject-level functional connectivity matrices and subsequently aligned to the group-average gradients of the typically hearing group. Because dimensionality reduction can introduce arbitrary sign flips and inconsistent component ordering across individuals, alignment is necessary to ensure comparability. Orthogonal Procrustes alignment was applied to each individual embedding^45,46^, which identifies the optimal linear transformation that maps individual gradients onto the group reference, thereby standardizing component order and orientation across individuals.

#### Association to Language and Literacy outcome

To examine the relationship between cortical gradient organization and behavioral outcomes, stepwise multiple linear regression analyses were conducted using IBM SPSS Statistics. The dependent variable was the standardized scores from the Clinical Evaluation of Language Fundamentals (CELF). For each model, gradient values from all 122 channels were entered as candidate predictors. Separate regression analyses were performed for each functional gradient (Gradient 1-3). Age at testing and age of first hearing intervention (hearing aid fitting) were included as covariates in all models to account for developmental effects and variability in hearing experience (i.e., hearing age). A forward stepwise selection procedure was employed. In this approach, a baseline model containing only the covariates was first estimated. Subsequently, gradient predictors were entered iteratively, with the variable explaining the largest additional variance added at each step, provided it met the statistical entry criterion (based on significance level). The procedure continued until no additional predictors significantly improved model fit. Model performance was evaluated using adjusted R^2^, and improvements over the baseline model were quantified using ΔR^2^, allowing us to identify most informative subset of gradient features associated with each behavioral outcome while controlling for covariates.

## Results

Demographic characteristics were compared across groups. The TH group (n = 25) had a mean age of 12.08 ± 3.11 years, the CI-H group (n = 25) 11.20 ± 2.68 years, and the CI-L group (n = 24) 13.46 ± 2.64 years. A one-way ANOVA revealed a significant effect of age across groups (p = .023), with the CI-L group being older on average. Sex distribution did not differ across groups (p = .96). Hence, age at testing was included as a covariate in all statistical analyses.

### Topographic organization of group specific connectivity gradients

Connectivity gradients demonstrated clear differences in both the spatial distribution and the embedding of regions within the gradient space across groups (**Figure 2**). For each group, the explained variance scree plots showed a characteristic rapid decay, with the first three gradients capturing the majority of variance and each subsequent component contributing marginally; subsequent analyses were therefore restricted to G1-G3. The steepness of this decay differed across groups with the first gradient accounting for ∼17.5% of the variance in TH children, 20% in CI-H and 21.5% in CI-L, indicating that a greater share of the connectivity structure loaded onto a single organizing axis in both CI groups. Moreover, the connectivity data revealed a gradient decomposition comparable to that reported in fMRI movie-watching studies^47^, in which distinct sensory and higher-order systems are separated across gradients rather than arranged along a single sensory-to-abstract hierarchy, supporting fNIRS as a viable modality for characterizing large-scale brain organization in pediatric populations.

**Figure 2:**
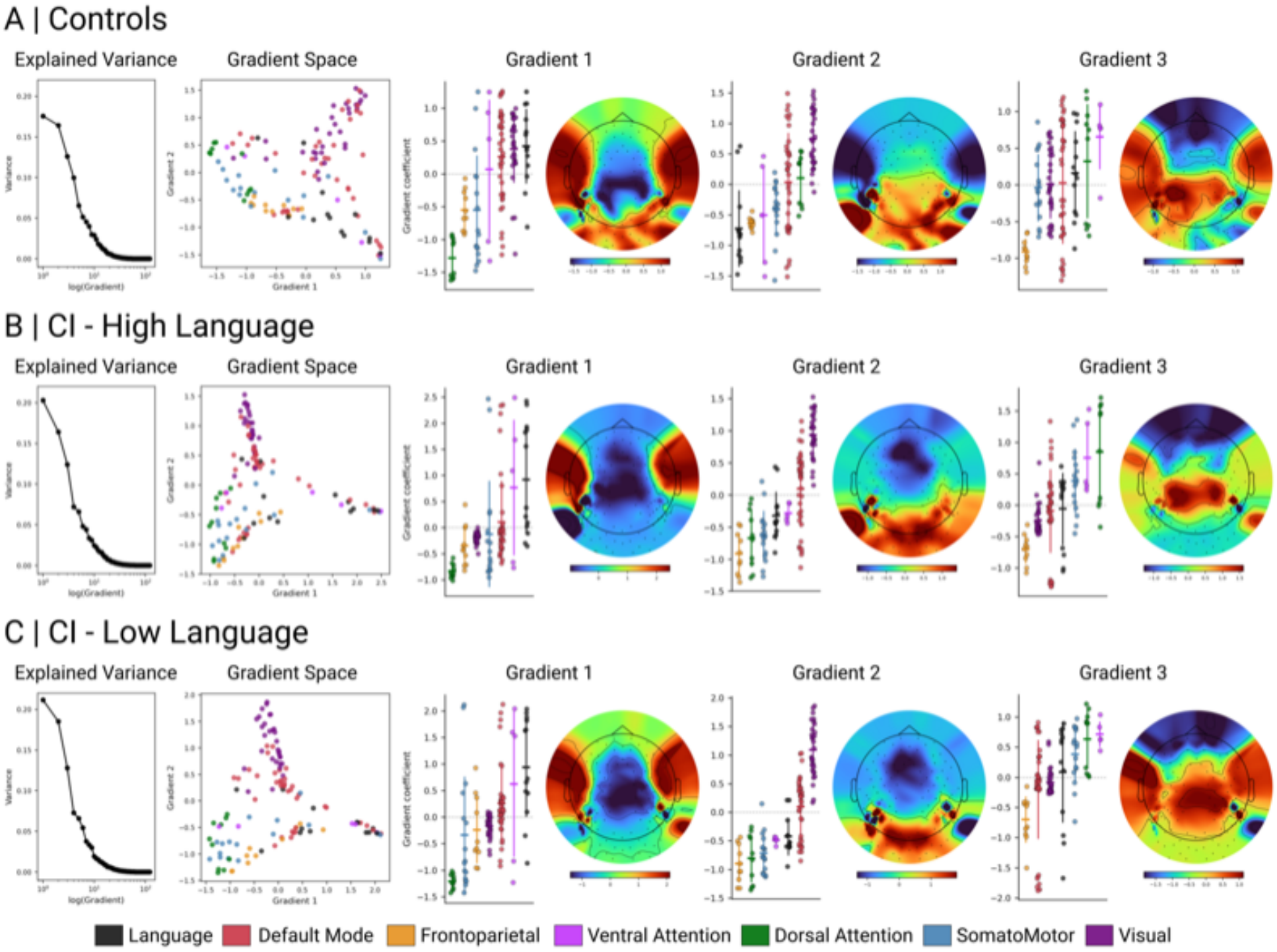
Unaligned gradient topoplots for all groups along with scree plot showing the explained variance for each gradient and distribution across the gradient space. For each group, panels show from left to right: a scree plot of the proportion of variance explained by each gradient (gradient index on a logarithmic scale); the 122 channels embedded in the space of Gradients 1 and 2; and, for each of Gradients 1–3, the distribution of channel coefficients by functional network (dots, individual channels; horizontal bars with vertical lines, network mean and standard deviation) next to the corresponding scalp map of channel coefficients, interpolated across channels with anterior at the top. Channels are colored by network: language (black), default mode (red), frontoparietal (orange), ventral attention (magenta), dorsal attention (green), somatomotor (blue), and visual (purple).

Gradient 1 in TH children separated channels over the precentral and postcentral gyri and the superior and middle frontal gyri, which carried the most negative coefficients, from channels over the bilateral superior and middle temporal gyri and lateral occipital cortex, which carried positive coefficients. This corresponds to dorsal attention channels occupying the most negative positions, followed by frontoparietal and then somatomotor channels, opposed at the positive pole by language, default-mode and visual channels, resulting in a topography that follows an anterior-superior to posterior-inferior axis (see graphs for each network next to Topoplots, **Figure 2**). In both CI groups the spatial expression of this axis changed substantially. Positive coefficients were confined to the bilateral superior and middle temporal gyri, while negative coefficients extended across the precentral and postcentral gyri and the medial superior frontal gyrus, reaching lower values than in TH children. Channels over lateral occipital cortex, which occupied the positive pole in TH children, took intermediate values in both CI groups and were no longer differentiated from surrounding channels along this axis. Gradient 1 in the CI groups therefore separated bilateral temporal regions from central sensorimotor channels, rather than following the anterior-superior to posterior-inferior axis observed in TH children. The range of gradient coefficients was also wider in both CI groups, consistent with the greater variance carried by this component. CI-H and CI-L showed comparable topographies, differing only in that frontoparietal channels in CI-H were positioned closer to dorsal attention channels, as in TH children.

Gradient 2 in TH children separated channels over the superior and middle frontal gyri and precentral gyrus, carrying negative coefficients and spanning the frontoparietal network, from channels over lateral occipital cortex extending into the bilateral middle and superior temporal gyri, which carried positive coefficients. Visual channels occupied the positive extreme, with dorsal attention channels positioned toward that pole, opposed by frontoparietal and language channels. Both CI groups retained the lateral occipital positive pole, but the temporal extension was largely absent, confining posterior differentiation to occipital channels and a small number of focal temporal sites. Negative coefficients correspondingly extended across the frontal gyri and precentral gyrus to include dorsal attention channels, which were no longer positioned with the visual network as in TH children, while language channels shifted to intermediate positions between the two poles. CI-H and CI-L showed similar topographies.

Gradient 3 in TH children placed channels over the bilateral superior and middle temporal gyri and the supramarginal and angular gyri at the positive pole, spanning the language, ventral attention and dorsal attention networks with some hemispheric asymmetry, opposed by channels over the anterior superior and middle frontal gyri of the frontoparietal network. Both CI groups retained this attention-to-control axis but redistributed it spatially. In CI-H, positive coefficients were concentrated over the precentral, postcentral and supramarginal gyri, with reduced involvement of the superior and middle temporal gyri seen in TH children. In CI-L, positive coefficients extended more continuously across the postcentral, supramarginal, angular and superior temporal gyri. In both CI groups, somatomotor channels shifted toward the positive pole and language channels moved to intermediate positions.

### Gradient dispersion across functional networks

To quantify group differences, we first aligned each participant’s gradients to the group-level gradients of the TH children using Procrustes rotation^45^. We then computed the interquartile range (IQR) of the channels’ gradient values within each functional network, which indexes how widely that network is dispersed along a given gradient axis. Dispersion differences were observed as detailed below for Gradients 1 and 3 and no network differed significantly on Gradient 2 (**Figure 3A**).

**Figure 3:**
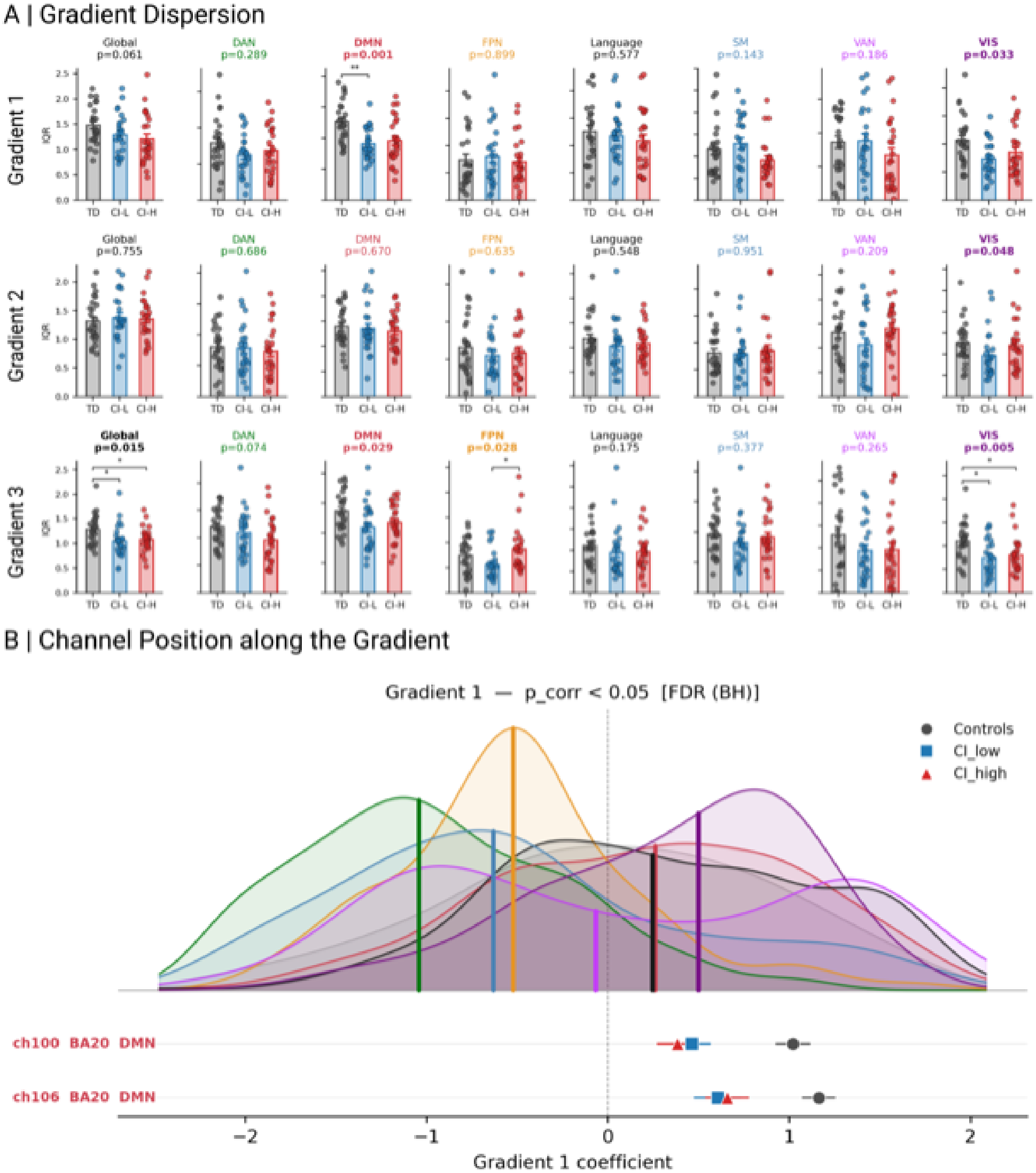
Gradient Dispersion and channel position along the gradient for significant gradients across all functional networks. Rows show Gradients 1–3. Bars show group means ± SD and dots show individual children (TH, gray; CI-L, blue; CI-H, red). Values above each panel are uncorrected omnibus p-values (Kruskal–Wallis), with bold indicating [p < 0.05]. Brackets mark pairwise comparisons (Mann–Whitney U) that were significant after false discovery rate (FDR) correction (*, p < 0.05; **, p < 0.01). (B) Channels whose position along Gradient 1 differed between groups after FDR (Benjamini–Hochberg) correction (p < 0.05): two inferior temporal channels (BA20) in the default mode network. Density curves show the distribution of Gradient 1 coefficients for each network in the TH group, with vertical lines at network means.

On Gradient 1, the group difference was significant in the DMN (p = 0.001) with the trend TH > CI-H > CI-L, and post-hoc correction confirming significantly lower DMN dispersion in CI-L than in TH children (p < 0.01). Visual network showed significant difference (p=0.033) between the groups as well with the same trend as DMN but did not survive the post-hoc correction. Global or whole brain (p = 0.061), DAN (p = 0.289), SM (p = 0.143), and VAN (p = 0.186) dispersion showed the same directional reduction in both CI groups without reaching significance. FPN (p = 0.899) and language (p = 0.577) networks were indistinguishable across groups, indicating that compression along the principal gradient affects default-mode and visual systems rather than the language network itself.

On Gradient 3, differences were more widespread, reaching significance globally (p = 0.015) and in the frontoparietal (FPN; p = 0.028), and VIS networks (p = 0.005) after post-hoc corrections. Globally, TH children showed greater dispersion than both CI groups, and CI-H and CI-L did not differ from one another. DMN and VIS again followed TH > CI-H > CI-L, with VIS post hoc tests significant for TH against both CI-L and CI-H (both p < 0.05) but DMN did not survive the correction. The FPN dissociated from this pattern: CI-H children showed significantly greater dispersion than CI-L children (p < 0.05) and were comparable to TH children, making FPN dispersion on Gradient 3 the only dispersion measure to separate the two CI subgroups. DAN showed a non-significant trend in the same direction (p = 0.074), while language (p = 0.175), SM (p = 0.377), and VAN (p = 0.265) networks did not differ.

### Channel position along the gradients

Dispersion indexes how widely a network is spread along a gradient as described above. However, two networks can show identical dispersion while occupying different positions on the gradient. We therefore tested each channel’s position along each gradient across groups, asking whether individual regions shift toward or away from other networks. Significant group differences (FDR corrected) were restricted to Gradient 1, where two channels, both located in inferior temporal DMN cortex, differed across groups (**Figure 3B**). In both channels, TH children occupied more extreme positive positions along the gradient than either CI group, which were positioned closer to the gradient center and did not differ from one another. These channels are the same inferior temporal sites that anchor one pole of the principal gradient, indicating that group differences in Gradient 1 arise from a repositioning of temporal default-mode cortex toward the middle of the hierarchy in CI children.

At an uncorrected threshold, a consistent pattern emerged across Gradient 1 (**Supplementary Figure 2**): TH children had the lowest Gradient 1 coefficients at channels sitting at the negative end of the axis (and the highest coefficients at channels sitting at the positive end, with both CI groups falling between these extremes. Interestingly, two channels showed the opposite arrangement, a somatomotor channel and a left inferior frontal language channel, where both CI groups had higher coefficients than TH children, with frontal language channel’s coefficient following a pattern of TH < CI-H < CI-L. Uncorrected effects on Gradients 2 and 3 (**Supplementary Figures 3 and 4**) were concentrated in DMN and visual channels, predominantly in posterior temporo-occipital cortex, with the same tendency for TH children to occupy more peripheral positions; the exception was a dorsolateral prefrontal FPN channel on Gradient 3 where both CI groups, and CI-H most strongly, were displaced further toward the negative pole than TH children. Overall, most cortical regions in CI children showed less differentiation from the rest of cortex than in TH children except for the left inferior frontal language region which interestingly showed an opposite pattern, sitting atypically far from the rest of cortex in CI children and furthest in the CI-L group.

### Association to Language outcome

Stepwise regression analyses showed that the inclusion of neural measures significantly improved the model fit for predicting behavioral outcomes in these children. For *Gradient 1*, the inclusion of neural predictors significantly improved model fit for the language outcomes relative to the baseline models. For <u>CELF</u>, the model showed a substantial increase in explained variance (baseline adjusted *R*^2^ = 0.296; final adjusted *R*^2^ = 0.813; Δ*R*^2^ = 0.517, *p* < .001), with contributing regions spanning a distributed network including visual cortices (right V2, V3), ventral occipitotemporal regions (right FFG), temporal language regions (bilateral MTG), temporo-parietal regions (bilateral SMG, left BA7 - Somatosensory association cortex), and frontal regions (right BA8, left DLPFC, left IFG). Similarly, for *Gradient 2*, the inclusion of neural predictors also significantly improved model fit, although the spatial pattern was more restricted relative to *Gradient 1*. The model showed a significant increase in explained variance (final adjusted *R*^2^ = 0.439; Δ*R*^2^ = 0.143, *p* < .001), with contributions from temporo-parietal (Right SMG) and left frontal/frontopolar regions. For *Gradient 3*, neural predictors again significantly improved model fit for CELF, with a pattern emphasizing temporal and ventral-occipitotemporal systems, alongside frontal contributions. The model improved (final adjusted *R*^2^ = 0.532; Δ*R*^2^ = 0.236, *p* < .001), with contributions from frontal regions (Left DLPFC, right BA10), temporal cortex (Right STG) and visual cortex (bilateral V2).

## Discussion

We used connectome gradient mapping to characterize the macroscale cortical functional organization in school-age children with CIs and typically hearing (TH) peers, and to examine whether the geometry of this organization accounts for persistent and clinically consequential variability in language outcomes after implantation. Three primary findings emerged. First, the dominant axis of cortical organization was substantially reorganized in both CI-H and CI-L children, with the principal gradient shifting from a typical anterior-superior to posterior-inferior organization towards a temporal-to-sensorimotor axis. Second, the cortical gradients were compressed in children with CIs, particularly within the default mode and visual systems, whereas language-network dispersion remained comparable to that of TH children. Third, the positions of individual cortical regions along the three gradients contributed significantly to the prediction of language performance. Together, these findings indicate that early auditory deprivation and subsequent implantation are associated with a reorganization of the macroscale cortical manifold that is largely shared across children, whereas language outcome is related to the residual spatial organization of specific cortical systems within that reorganized architecture. Thus, the presence of cortical reorganization itself may not distinguish children with stronger versus weaker language outcomes; rather, outcome variability may emerge from how individual cortical regions remain positioned within the reorganized manifold.

### Gradient organization in school-aged children during naturalistic stimuli

Before interpreting group differences, it is important to establish that the gradients identified here are expected for this population and methodological context, particularly because, to our knowledge, no previous study has characterized cortical gradients using fNIRS connectivity in school-age children during naturalistic viewing. In the TH group, the principal gradient did not reproduce the canonical unimodal-to-transmodal axis described primarily in adult resting-state fMRI studies, in which visual and somatomotor cortices occupy one pole and the default mode network occupies the opposite pole^5,6^. Instead, dorsal attention, frontoparietal, and somatomotor systems occupied one extreme, whereas visual, default mode, and language systems occupied the other, producing a topography that followed a predominantly anterior-superior to posterior-inferior spatial axis. This organization is consistent with findings from recent literature. First, the principal gradient has been shown to be developmentally late emerging. In a sample spanning 6-17 years of age, the dominant axis of connectivity in children was anchored within unimodal cortex, separating somatomotor and auditory regions from visual areas, and transitioned toward the adult-like unimodal-to-transmodal configuration during adolescence^48^. Longitudinal work similarly indicates that the primary-to-transmodal gradient emerges as the principal gradient only around early adolescence and subsequently accounts for an increasing proportion of connectivity variance^49^. Thus, the organization observed in our school-age TH participants may reflect a similar developmental stage of cortical hierarchy and hence differs from the canonical adult axis. Second, gradients derived during naturalistic stimulation differ systematically from those obtained during resting-state conditions. Movie viewing has been shown to produce modality-specific gradients rather than a single unimodal-to-transmodal axis, with distinct hierarchies anchored in sensorimotor, visual, and auditory/language cortex^47^. The three gradients observed in our TH group are broadly consistent with this framework: Gradient 1 was characterized by a dorsal sensorimotor/attentional organization, Gradient 2 by a visually anchored organization, and Gradient 3 by a control-related axis involving language and attention systems relative to frontoparietal cortex. The third gradient, in particular, resembles the previously described “representation-modulation” dimension, which separates default mode and primary sensory regions from frontoparietal, salience, and dorsal attention systems and has been interpreted in relation to attentional modulation^50^. Together, these developmental and methodological considerations support the interpretation that the gradients identified here capture meaningful aspects of cortical organization in school-age children during naturalistic stimulation.

### Topographic reorganization of connectivity gradients in children with CIs

The most significant group-level difference was a reorganization of the principal gradient. In both CI groups, the topography of Gradient 1 shifted from the dorsal-to-ventral configuration as seen in TH children to one in which both CI groups had more strongly separated bilateral temporal regions from central sensorimotor cortex. An auditory/language-related organization that has been described as a third gradient during naturalistic processing in typically developing adults^47^ was expressed along the principal gradient in children with CIs. Together with the greater proportion of variance captured by Gradient 1 in the CI groups, this indicates that the separation of temporal from sensorimotor regions became the dominant axis of connectivity variation in children with CIs. Importantly, the reorganization was observed in both CI-H and CI-L, indicating that the reorganization indexes the consequences of early deafness and hearing intervention rather than current language competence. This distinction is important for understanding outcome variability, as it suggests that the presence of CI-associated reorganization itself may not determine language outcome; rather, individual differences in the residual organization of cortical regions within this reorganized architecture may be more closely related to language performance. The shift of the of the auditory-language axis to the principal gradient offers a framework for interpreting this reorganization in the CI groups, temporal language regions occupied more extreme positions along the principal gradient, indicating greater differentiation of their connectivity profiles from central sensorimotor regions. Gradient position does not directly measure information-processing distance or hierarchical abstraction, but the altered topology is consistent with a system in which speech-related information is less automatically absorbed into general-purpose integrative processing and must instead be transferred across a larger representational distance. Such reorganization may contribute to the persistent demands associated with spoken-language processing in children with CIs, even after substantial improvements in basic speech perception^51–55^.

Changes in the attention systems provide a complementary perspective. Ventral attention regions were positioned closer to temporal and language regions along Gradient 1, whereas dorsal attention regions occupied the opposite pole and were no longer closely aligned with visual cortex along Gradient 2. The closer relationship between ventral attention and language systems is consistent with evidence that cingulo-opercular and ventral-frontal control systems contribute to adaptive regulation during degraded listening^55–58^. Given the degraded auditory input provided by cochlear implants, the closer alignment of ventral attention and language systems in children with CIs may reflect greater integration of attentional control with speech-language processing. Although our data cannot determine whether this reorganization reflects increased attentional demands, they suggest a reorganization of the relationship between attentional-control and speech-language systems in children with CIs. Moreover, the altered position of dorsal attention relative to visual cortex should not necessarily be interpreted as reduced visual-attentional specialization. Congenital deafness has been associated with enhanced recruitment of visual-attention (MT+/V5) and posterior parietal systems during peripheral attention^59–61^. Our findings instead suggest that the relationship between dorsal attention and the visual system may be reorganized within the broader cortical manifold and reflect a reorganization of the relationship between dorsal attention and other cortical systems. Thus, visual attention may remain enhanced or specialized in children with early auditory deprivation while its relationship to the broader cortical architecture is reorganized.

### Gradient Dispersion - Network-specific differentiation and language outcome

Gradient dispersion provides a measure of functional heterogeneity within a network, with broader spread indicating greater differentiation of regional connectivity profiles and narrower spread indicating greater functional homogenization^62,63^. In children with CIs, dispersion of the default mode network was significantly reduced along Gradient 1, with a similar pattern across several systems on Gradient 3. Visual network dispersion showed a similar trend on Gradient 1, with both DMN and visual dispersion following a TH > CI-H > CI-L pattern, whereas language-network dispersion did not differ between groups. Thus, CI-associated reorganization was not characterized by uniform compression of the cortical manifold. Rather, differentiation was selectively reduced within transmodal and visual systems, while the internal organization of the language network remained comparable to that of TH children.

This pattern is relevant to the broader question of how sensory restoration interacts with the developing cortical hierarchy. Recent work in congenitally sensory-deprived adults suggests that the global hierarchical scaffold can remain preserved despite selective contraction of modality-related gradients, with experience-dependent reorganization occurring along pre-existing organizational axes rather than through the emergence of entirely new ones^14,15,64^. Our findings extend this framework to suggest that, in school-age children with CIs, reduced cortical differentiation is concentrated in transmodal and visual systems rather than uniformly affecting the language network or the auditory-language system. The reduced DMN dispersion is particularly notable in the context of cortical maturation. Developmental refinement of the cortical hierarchy involves increasing differentiation of transmodal cortex, with default-mode regions continuing to expand and become more selectively positioned along macroscale gradients through adolescence^48,49^. The narrower DMN organization observed in children with CIs therefore suggests that early auditory deprivation and subsequent sensory restoration may alter the developmental expansion of transmodal differentiation. Although the cross-sectional design of this study prevents us from determining whether this reflects delayed maturation or a persistent reorganization, the finding identifies transmodal differentiation as a potential constraint on the developing cortical architecture within which language skills are acquired. Regional analyses further reinforced this selective reorganization. Two inferior temporal DMN sites showed significantly reduced differentiation in both CI groups, whereas the left inferior frontal language region showed the opposite pattern, occupying more extreme positions in CI children, particularly CI-L. Together, these contrasting patterns suggest that sensory restoration is associated with a redistribution of cortical differentiation rather than uniform compression.

Frontoparietal control network (FPN) dispersion on Gradient 3 was greater in CI-H than in CI-L children and comparable to that of TH children. Frontoparietal regions couple with the default mode network during movie viewing^65,66^. Further, in adults, these frontoparietal networks contribute causally to word report from degraded speech ^67^. Executive control is among the neurocognitive domains most consistently associated with language outcome in children with CIs^67–69^. Verbal working memory and fluency-speed relate more strongly to speech-language skills in CI users than in typically hearing peers, consistent with greater reliance on controlled processing to compensate for effortful spoken-language processing^70^. In our results, FPN dispersion in CI-H children was closer to that of TH peers than was that of CI-L children, suggesting that CI-H children may use context, memory, and prediction more effectively to recover meaning from the audio-visual input.

### The language network is preserved despite reorganization

One important finding was that language-network dispersion did not differ between CI and TH children across any gradient, despite substantial reorganization of the broader cortical manifold. This argues against a simple de-differentiation account in which early auditory deprivation leads to a loss of functional specialization within language cortex. Instead, language-related regions retain their internal heterogeneity while their position within the cortical manifold is reorganized, now defining the dominant axis of connectivity variation. The absence of group differences along Gradient 2 further suggests that this reorganization cannot be explained simply as a realignment of auditory-language cortex toward intact visual systems. Rather, the altered organization appears to involve the broader relationships among sensory, attentional, and transmodal systems. This distinction is important because it frames cross-modal reorganization as a more distributed reorganization of the cortical hierarchy rather than a simple shift from visual to auditory dominance^9,71,72^.

Moreover, this distinction between shared reorganization and individual variability becomes particularly important for language outcome. Across all three gradients, adding neural predictors significantly improved prediction of CELF performance relative to baseline models. The contributing regions spanned visual, temporal, temporoparietal, and frontal cortex rather than being restricted to the language network or a single gradient. Thus, language outcome was related not simply to the magnitude of cortical reorganization, but to the specific configuration of regions within the reorganized manifold. This pattern helps explain why similar topographic reorganization is observed in both CI-H and CI-L despite their differences in language performance. Importantly, DMN and visual systems showed reduced dispersion, indicating reduced within-network differentiation, whereas individual temporal, parietal, frontal, and visual regions contributed to language prediction through their positions along the gradients. Thus, better language outcomes were not necessarily associated with a more typical overall cortical organization, but with specific relationships among cortical systems within the reorganized hierarchy.

### Sensory restoration framework and developmental outcomes

One question we asked in this study was whether a cortical architecture that developed in the absence of normal auditory input can accommodate its restoration. Our findings indicate that it can, but not by simply returning toward the typical developmental configuration. Instead, the auditory-language axis, which occupied a subordinate position in typically hearing children, became the principal gradient in children with CIs and accounted for a greater proportion of connectivity variance. This pattern differs from findings in congenitally sensory-deprived adults, in whom the global hierarchical scaffold is relatively preserved, and reorganization is more closely tied to modality-specific axes^14,15^. Although we cannot determine whether the altered dominant gradient reflects deprivation, implantation, sensory restoration, or their interaction, a further consideration is that the typically hearing configuration is itself still maturing at this age. In typically developing children, the principal gradient is anchored in unimodal cortex and shifts toward an adult-like sensory-to-transmodal axis during adolescence^48^, while connectivity along the sensorimotor-association axis continues to be refined^73^. The altered dominant gradient in children with CIs may therefore reflect a different developmental trajectory, a difference in timing, or both, which this study cannot distinguish. The findings nonetheless suggest that restoration during ongoing cortical development is accommodated through reorganization of the existing hierarchical architecture, rather than through a return to its typical configuration observed at the same age. Importantly, this accommodation was accompanied by reduced differentiation of transmodal and visual systems, indicating that greater prominence of auditory-language organization occurred alongside selective redistribution of cortical differentiation rather than expansion of the hierarchy as a whole.

A second question was whether the reorganization observed after early auditory deprivation is itself related to developmental language outcome. The shared reorganization of the principal gradient across CI-H and CI-L indicates that the magnitude of this broad topographic shift does not distinguish children with stronger from weaker language performance. Instead, outcome was associated with the organization of specific regions within the reorganized hierarchy. In particular, language performance was related to the positioning of temporal, parietal, frontal, and visual regions across the three gradients, suggesting that developmental outcome depends less on whether the cortex undergoes reorganization than on how the resulting configuration is structured. This perspective may help explain why conventional measures of auditory performance or regional activation alone do not fully capture the substantial heterogeneity in language outcomes after pediatric implantation. More broadly, the findings suggest that sensory restoration reshapes rather than simply weakens cortical hierarchy, with selective changes in functional differentiation that may constrain developmental language outcomes.

## Conclusion

The macroscale organization of cortex provides the architecture within which language develops. Early auditory deprivation and subsequent cochlear implantation are associated with a reorganization of this architecture rather than a return to the typical developmental configuration. In children with CIs, auditory-language systems became more prominent along the principal axis of cortical organization, while transmodal and visual systems occupied a narrower range of this reorganized space. At the same time, the internal differentiation of the language network was preserved. This broad reorganization was shared by children with stronger and weaker language outcomes and therefore did not, by itself, distinguish developmental performance. Instead, individual differences in the organization of higher-order and sensory systems within the reorganized hierarchy were associated with language outcomes. Thus, sensory restoration provides access to the missing input, but developmental outcome is constrained by the cortical hierarchy into which that restored sensory input is processed.

## Data Availability

Identifiable patients’ data used for the study cannot be shared because of the agreement signed with the participants. However, partially analyzed, deidentified fNIRS and behavioral data could be shared with appropriate request and IRB approval letter to the corresponding author.

## Code Availability

The relevant codes used in the study will be made available via a Github link after the publication.

## Author Contribution

**NK** Formal analysis, Methodology, Data curation, Conceptualization, Writing - Original draft, Writing - Review and editing

**KHN** Formal analysis, Methodology, Software, Writing - Original draft

**AB** Data curation, Writing - Review and editing

**MLD** Data curation, Methodology, Project administration, Writing - Review and editing

**SN and JW** Data curation, Methodology, Project administration

**VG** Writing - Review and editing, Project administration, Funding acquisition

## Acknowledgement

We would like to thank Oberkotter Foundation (https://oberkotterfoundation.org/) for providing funding support for the study. The foundation did not influence research question, data acquisition, analysis or findings of this study.

